# Genome-resolved metatranscriptomics reveals dominant biogeochemistry in an Antarctic methane seep

**DOI:** 10.64898/2026.12.17.774759

**Authors:** Zhenyu Li, Jacob H. Wynne, Andrew R. Thurber

## Abstract

Antarctica represents a large and climatically vulnerable reservoir of methane with many recently discovered seeps. However, the microbial community and the biogeochemical processes that limit and are impacted by the release of methane from Antarctic cold seep sediments remain poorly understood. Through metagenomics and metatranscriptomics, we carried out a genome-resolved study of an emerging Antarctic cold seep and explored how the microbiome was impacted by increased methane concentrations. We recovered 304 medium to high-quality metagenome-assembled genomes (MAGs) representing a functionally and taxonomically diverse, yet poorly constrained community, indicating the potential of abundant Antarctic endemic microbial taxa. Metatranscriptomic mapping revealed depth-stratified microbial activity and gene-specific changes in response to methane exposure. MAGs identified as *Methanococcoides alaskense*, relying predominantly on methylotrophic methanogenesis, exhibited observable downregulation of methanogenic and energy generation genes under methane incubation. Denitrification was active, with *Psychromonas spp.* driving nitrate reduction in the deep sediment and sulfur-oxidizing bacteria mediating the subsequent denitrification steps, the latter appearing to be slowed in the presence of methane. Sulfate reduction was significantly more active in surface sediment, carried out predominantly by *Desulfocapsa*, *Desulforhopalus*, and *Desulfomarina*, with methane presence potentially causing different effects to their activity across depths. Together, these findings reveal a diverse and stratified microbial community in Antarctic cold seep sediments, with methane incubation influencing nitrogen and sulfur cycling in a depth-dependent manner.

**Importance:** Large reservoirs of methane hydrates found in Antarctica are particularly vulnerable to climate change, capable of releasing methane into the atmosphere and accelerating climate change. The sources and sinks of methane, as well as the potential for methane release to shift the dominant biogeochemical processes in the sediment, either through shifting nutrient availability or redox distributions are of critical importance to overall ecosystem functioning. Our study revealed stratified microbial activities in different layers of the sediment including changes in methane, nitrogen, and sulfur cycling. This highlights the multifaceted impact of methane release throughout both divergent responses of particular microbial taxa that in turn impact fundamental ecosystem processes of Antarctic benthic ecosystems.

## Introduction

Methane is a potent greenhouse gas and contributes 30% of current global warming (1, 2), with the ocean contributing approximately 13% of natural emissions (3). Marine methane can be produced biologically through methanogenesis (4), or through geological processes, both of which can contribute to vast repositories in the marine realm, and form methane hydrates under specific pressure and temperature states (5, 6). Methane leaks from these subsurface reservoirs, leading to the formation of methane seeps, or cold seeps, habitats where the chemical energy stored in methane is either directly or indirectly harvested to fuel unique and often dense biological assemblages. While these habitats are often viewed as a steady state, hydrates are climate-sensitive, where climate change can increase the amount of methane released impacting greenhouse gas forcing (7, 8).

20% of the global reservoir of methane hydrates are found in Antarctica (9). However, the biological processes that occur where this methane is released, and thus the mechanism by which methane is oxidized to carbon dioxide prior to release to the atmosphere, remain largely unknown. Additionally, Antarctica has a shallow Gas Hydrate Stability Zone, making its hydrate reservoirs particularly vulnerable to climate change (10, 11). This region also appears to be dynamic, with recent discoveries of widespread emergent seepage in shallow regions in the Ross Sea (12, 13). Overall, Antarctic methane seeps are predicted to be increasingly abundant and highly relevant to a diversity of ecosystem processes in the time of climate change. Therefore, an important component of this is to understand the impact of Antarctic methane release on the microbially mediated biogeochemical cycles in addition to the sources and sinks of a greenhouse gas.

Microbial communities provide an ecosystem service by consuming methane via both anaerobic and aerobic methanotrophy. Anaerobic oxidation of methane (AOM), carried out by anaerobic methanotrophic archaea (ANME), is most commonly performed in consortia with sulfate-reducing bacteria and in anoxic, methane-rich marine sediments; these taxa are most abundant at redox horizons where sulfate (from above) with methane (from below) converge (14, 15, 16, 17). Sulfate-dependent AOM consumes 70-90% of the methane before the methane reaches the water column (18). The methane that escapes this initial and barely energetically favorable reaction is then oxidized aerobically by a diversity of bacterial lineages (19, 20). Together, these methane oxidation processes can both stimulate productivity and concurrently alter numerous sediment biogeochemical processes (21, 22, 23, 24).

Globally, microbial taxa within the sediment drive significant biogeochemical cycling pathways, including carbon, nitrogen, and sulfur, that in turn can impact the flux of these chemicals from the sediment, with ramifications throughout marine ecosystems (25). Cold seep sediments host a taxonomically diverse group of denitrifiers and diazotrophs whose activity in driving nitrogen cycling are influenced by methane (26, 27, 28). Sulfur oxidation and reduction, as resolved through divergent gene expression, has also been shown to be impacted by methane presence in marine sediment (29, 30, 31).

Antarctica is a very understudied ecosystem with high levels of endemism in addition to its global relevance (32, 33). Previous studies have shown the diverse functional capabilities of the Antarctic sediment microbiome to be involved in biogeochemical cycles (34, 35). However, we currently do not have a clear understanding of how such activity changes in the presence of methane, which would influence key nutrient availability and broader community assemblages in Antarctic sediment when a cold seep emerges. Fundamentally, we lack a basic understanding of the taxonomic and functional diversity of core ecosystem microbially mediated processes in Antarctic sediment.

In this study, through conducting genome-resolved metagenomics and metatranscriptomics, we characterize the Antarctic shallow sediment microbial communities and explore how their physiology, especially pertaining to biogeochemical cycling, is impacted by the increased methane concentration in emerging cold seeps. By assembling Metagenome Assembled Genomes (MAGs) and comparing transcripts produced by the community in different methane incubation conditions, we addressed the following questions: (1) What microbial species are found in Antarctic marine sediments, and what is their functional potential? (2) How is gene expression related to methane, nitrogen, and sulfur cycling impacted by methane incubation across the detected MAGs? (3) What are the genome-resolved physiological responses behind such observed expression changes by the dominant taxa involved in biogeochemical cycling?

## Methods

### Study site

Sediment samples were collected at the Cinder Cones Seep (CCS) located at 77° 47.998’ S and 166°40.241’ E, and at the McMurdo Intake Jetty (Jetty) located at 77° 51.069’ S and 166° 39.855’ E (Figure 1). CCS was an emerging seep that first started seeping methane in 2011, marked by the appearance of microbial mats at the site. Methane concentrations in the sediment increased to 0.7 mM in the presence of co-occurring sulfate and sulfide, but without a marked sulfate-methane transition (13). Methane flux and seepage continued through 2023 (12), including when the sample collection was conducted in this study. The Jetty was considered an off-seep site where methane concentrations were below detection limits in 2022.

**Figure 1.**
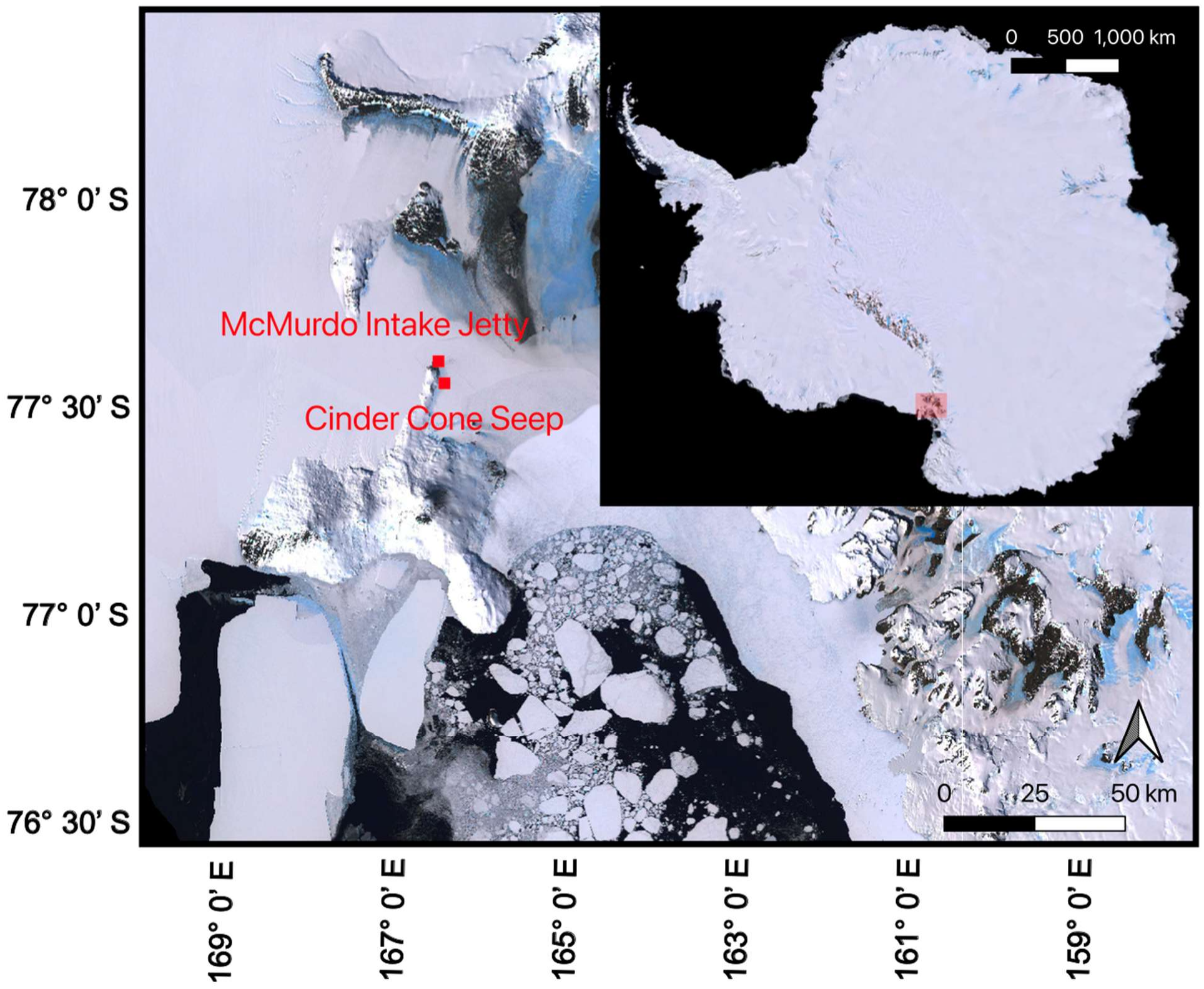
Location of the studied region in Antarctica, the Cinder Cone Seep and the McMurdo Intake Jetty, where sediment samples were originally collected. The map was modified from the Landsat Image Mosaic of Antarctica (LIMA).

### Sample collection and incubation

A detailed description of the sample collection and incubation procedure was described by Wynne et al. (36). Briefly, 2022 CCS samples were divided into 3 depths: 0-3 cm, 3-6 cm, and 6-9 cm, and in the analysis of this project, 3-6 cm and 6-9 cm samples were combined and termed “deep sediment”, while 0-3 cm sediment was termed “surface sediment”. For 2023, the sediments were sectioned into two depths, 0-4 cm and 4-8 cm, and in the analysis of this project, the 4-8 cm samples were termed “deep sediment”, and the 0-4 cm samples were termed “surface sediment”. The Jetty samples were collected in 2022 at 20m water depth and only sequenced for metagenomics after incubation and not metatranscriptomics. After incubation, samples were stored at −80 °C with a 1: 1 mixture of DNA/RNA Shield (Zymo Research; CA, USA) until extraction.

### Nucleic acid extraction and sequencing

Zymobiomics DNA/RNA Miniprep Kit (Zymo Research, CA, USA) was used to extract DNA and RNA from the sample using the manufacturer’s protocol. Extraction yield was measured through Qubit Fluorometric Quantification following the standard protocol (Thermo Fisher Scientific; MA, USA). The metagenomic library was prepped by the Nextera XT Library Preparation Kit, and the metatranscriptomic library was prepared by rRNA depletion using the Ribo-Zero Plus Microbiome Depletion Kit (Illumina; CA, USA) followed by the Illumina Stranded Total RNA Prep (Illumina; CA, USA). The metatranscriptome library was purified and concentrated using the Clean and Concentrator Kit (Zymo Research; CA, USA). Samples were analyzed on an HSD5000 tape station (Agilent; CA, USA) for quality control. Library prep, quantification, and sequencing were done at Oregon State University’s Center for Quantitative Life Sciences (CQLS) and sequenced on the NextSeq 2000 with 150x2 bp runs.

### Data quality control, assembly, and binning

Fastp (v0.23.2; 37) was used to filter out low-quality and contaminated reads with default settings, including a quality score cut-off of 15 for the paired-end reads, for both metagenomics and metatranscriptomic reads. Processed metagenomic reads were assembled using SPAdes genome assembler (v4.2.0; 38) with the metaSPAdes pipeline (39) using default parameters. BASALT (v1.2.1; 40) was then used to bin the assembled metagenomic contigs with the raw reads using the short reads, single assembly pipeline. The CheckM2 (v1.1.0; 41) “predict” command was used to assess the quality of all assembled MAGs, and MAGs with greater than 50% completeness and less than 10% contamination were termed medium quality MAGs and kept for downstream analysis (42).

### Metagenome gene annotation and phylogenetic analysis

Prodigal (v2.6.3; 43) was used to predict open reading frames (ORFs) in all medium quality MAG contigs using the “meta” option. Annotation to characterize the functional capabilities of each ORF was done using KofamScan with default settings (v1.3.0; 44). Results were compared across methods to assess for general agreement, and the KofamScan outputs were ultimately retained for downstream analysis because they were linked to KEGG (45), which was used extensively during metabolic reconstruction.

GTDBtk (v2.6.1; 46) classify_wf was used to taxonomize all MAGs using the reference database r226 and the “--skip_ani_screen ” command. GTDBtk de_novo_wf was then used to construct phylogenetic trees for the MAGs against reference data r226. The archaeal tree was built with the outgroup taxon p_Altiarchaeota, and the bacterial tree was built with the outgroup taxon p_Patescibacteriota. The produced tree was processed in R (version 4.6.0) with the APE package (v5.8-1; 47) and visualized in iTOL (v6; 48).

### Metatranscriptome read alignment and downstream analysis

SortMeRNA (v6.0.2; 49) was used to filter out rRNA from metatranscriptome samples against the provided v4.3 default database using the filtered paired-end reads and the command “--fastx --paired-end --aligned”. The subread (v2.0.1; 50) package was used for read mapping. First, the subread-buildindex command was used to create an index with all metagenome contigs from all medium quality MAGs. Next, subread-align was used to map the processed metatranscriptome reads onto the index with default settings. The produced BAM files for each sample were processed using SAMtools (v1.19.2; 51) with “sort”, “index”, and “indexstats” commands to produce a TSV file for each sample that was subsequently processed in R (version 4.6.0) with the tidyverse package (52) and illustrated with ggplot2 (53). ALDEx2 (v1.44.0; 54) was used to test for significance in transcript abundance.

Transcript abundance was normalized as transcripts per million (TPM) to account for differences in gene length and sequencing depth. Average read length for each sample was obtained using the “stats” command in Seqkit (v2.12.0; 55). For each gene, a length-normalized count was calculated as *tg* = (reads mapped × read length) / gene length, where reads mapped represents the number of metatranscriptomic reads assigned to the gene, read length was the sample-specific average read length, and gene length was the predicted coding sequence length. The TPM scaling factor (*t*) was calculated by summing *tg* across all genes within each sample, and TPM was calculated as TPM = (reads mapped × read length × 10⁶) / (gene length × *t*). Differential expression in response to methane was quantified as Log₂ fold-change (Log₂FC) = Log₂((TPM_+Methane_ + 1) / (TPM_-Methane_ + 1)), where TPM_+Methane_ and TPM_-Methane_ represent transcript abundance under methane-present and methane-absent conditions, respectively. TPM and Log2FC values for each MAG and associated genes were averaged across three biological replicates and reported in the Results.

Pathway completion was calculated based on KEGG Orthology IDs from KoFamScan annotations computed with Boolean logic from pathway definitions. Amino acid degradation, lipid degradation, and carbohydrate degradation pathway definitions were from Yan et al. (56), and pathway completeness for the rest of the category was calculated using the kegg-pathways-completeness tool with the “give_completeness” command (v1.4.3; 57). Due to the low completeness of some MAGs and gene redundancy present in some of the pathways, pathways were considered present if 75% of the required genes were found, suggesting potential for functions, and partially present if they were 50% complete. The TPM and Log2FC of the given gene in the given MAG taxon were averaged across three replicates to produce bubble heatmaps. In metabolic reconstruction, 4 MAGs with the highest quality score from each taxon were chosen for analysis. All MAGs were used in the case that a taxon had fewer than 4 MAGs. KEGG Mapper Reconstruct output was used for gene presence/absence in each MAG. The bubbles in metabolic reconstruction showed the average TPM and Log2FC values across 3 replicates, as well as averaged for all the subunits of the protein and all MAGs surveyed, which were specified in the results section.

## Results

### Overview of Metagenome and Metatranscriptome Data

Metagenomics sequencing produced a mean read depth of 39.3 million (± 8.4 million) reads across 34 samples. After assembly, the average number of contigs in each sample was 4.3 million (± 0.7 million). A mean of 35.6 million (± 5.9 million) raw metatranscriptomic read pairs per sample was produced among the 12 samples across 3 replicates. After quality control, an average of 26.6 million (± 6.0 million) read pairs per metatranscriptome sample was obtained, and an average of 2.6% (± 0.6%) of reads from each sample were mapped to our obtained MAGs.

### Surveyed MAGs Overview

548 MAGs were resolved, representing a taxonomically diverse Antarctic seep microbiome (Figure 2). Of these, 304 medium-quality MAGs (completeness > 50%, contamination < 10%) were used for downstream analysis with a median of 67.81% completion, 2.29% contamination, N50 of 4.32 kbp, and a median of 596 contigs in each MAG (Table A1). 10 MAGs were classified as Archaea, including 4 identified in the genus MP8T-1 in the family Thorarchaeaceae, 4 classified as *Methanococcoides alaskense* (97.39%-97.51% closest genome ANI), and 1 MAG categorized as *Nitrosopumilus sp937875805* (97.17% closest genome ANI). Of the 292 classified as bacterial MAGs, the most abundant phyla were Actinomycetota, Bacteroidota, Desulfobacterota, and Pseudomonadota, with families such as Rhodobacteraceae (29 MAGs), UBA5794 (23 MAGs), and Poriferihabitantaceae (22 MAGs) most frequently found within our dataset. Only 34 out of 304 MAGs were taxonomized to the species level (11.18%), and 2.30% did not have identified orders. 2 MAGs were unclassified at the domain level.

**Figure 2.**
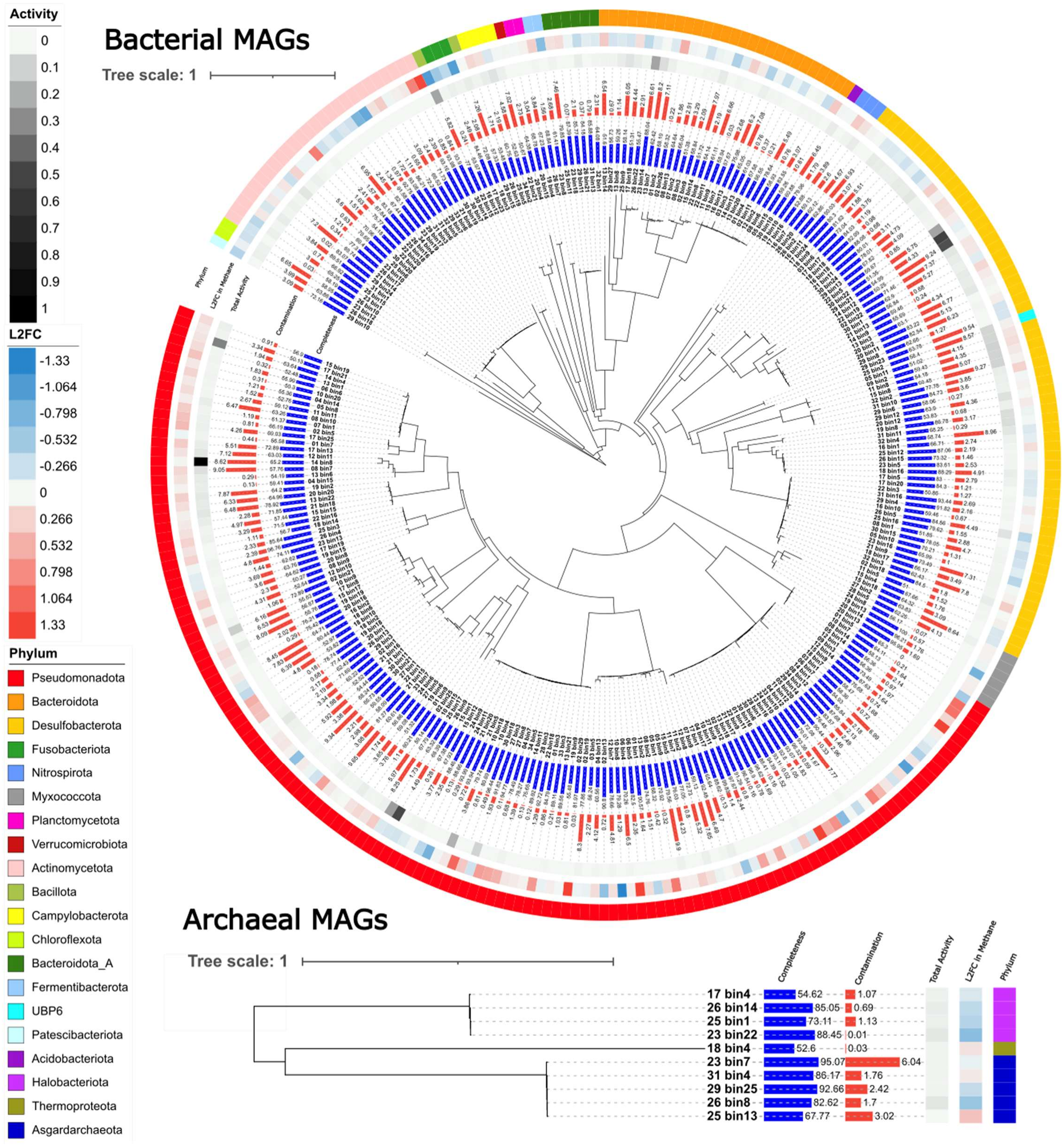
Phylogenetic genome tree showing the diversity, genome quality, and expression level of the bacterial and archaeal lineages. The tree was constructed based on the concatenated alignment of single-copy domain-specific marker genes by GTDB-Tk. Bar charts in the 2 innermost rings show completeness and contamination percentages, indicating the genome quality of each MAG. The inner heatmap indicates the total TPM mapped to each MAG summed across depth and incubation condition. The legend displays normalized values relative to the maximum value in the dataset. The outer heatmap reflects the Log2FC in TPM mapped to each MAG in each incubation condition, summed across depth, with red indicating increased activity under methane incubation. Outermost bands with different colors show the phyla of all the bacterial and archaeal lineages found in the Antarctic methane seep through our bioinformatics pipeline.

Metatranscriptome read-mapping onto individual MAGs revealed highly uneven expression levels across communities and between related species. Of the MAGs that have a domain-level taxonomy, the median value of expression per MAG was 3323.5 TPM, and the mean was 13157.9 TPM, signalling a heavily right-skewed distribution, with a maximum of 383840.6 TPM mapped to *JACNJF01 sp.* in the phylum Pseudomonadota (14_bin8) and a minimum of 15.1 TPM mapped to *SG8-38 sp964195565* in the phylum Myxococcota (20_bin13). Other highly expressed MAGs include *Desulfomarina sp.* within phylum Desulfobacterota (29_bin21; 199350.6 TPM) and *Psychromonas sp.* within phylum Pseudomonadota (23_bin14; 189395.1 TPM). The majority of the MAGs had relatively low gene expression (237 MAGs had less than 10000 TPM).

Comparing metatranscriptomes from paired-methane incubation experiments revealed a slight increase in overall activity in the presence of methane, with a mean Log2FC of 0.04 and a median Log2FC of 0.03. Although no statistical significance was found, the activity of *JAAELZ01 sp.* in the phylum Pseudomonadota (02_bin29; 1.83 Log2FC) was the most increased in the presence of methane, followed by *Arenicella sp.* within phylum Pseudomonadota (06_bin5; 1.39 Log2FC). The activity of *Arenicella* sp. in the phylum Pseudomonadota (10_bin8; −1.32 Log2FC) decreased the most in the presence of methane, followed by *G963666005 sp.* within phylum Bacillota (22_bin15; −1.06 Log2FC). No strong, consistent patterns in activity level in response to methane with phyla were observed, except for methanogenic MAGs from phylum Halobacteriota, all of which showed decreased activity (Figure 2).

### Community difference between depth

Differences in the community were observed between surface and deep sediment, and the activity for most of our resolved MAGs was different between these two depth horizons. Significant differences were found in 13 MAGs, including *Sulfurovum sp.* (34_bin2; p = 0.002), *Desulforhopalus sp.* (22_bin19, p = 0.007), and *UBA9214 sp.* (25_bin3; p = 0.02). *GCA-001735895 sp.* (14_bin8; 178386.8 Surface TPM; 205453.8 Deep TPM) was the exception that was universally active in both surface and deep sediment. Outside of this, *Desulforhopalus sp.* (14_bin12; 144354.5 Surface TPM) and *Desulfomarina sp.* (29_bin21; 88513.1 Surface TPM) dominated surface microbial activity: all were MAGs involved in sulfur cycling. While *Psychromonas sp.* (26_bin9; 173835.1 Deep TPM), *Psychromonas sp.* (25_bin17; 89314.2 Deep TPM), and *SNAP01 sp.*(23_bin14; 57962.1 Deep TPM) were most active in the deep sediment (Figure 3).

**Figure 3.**
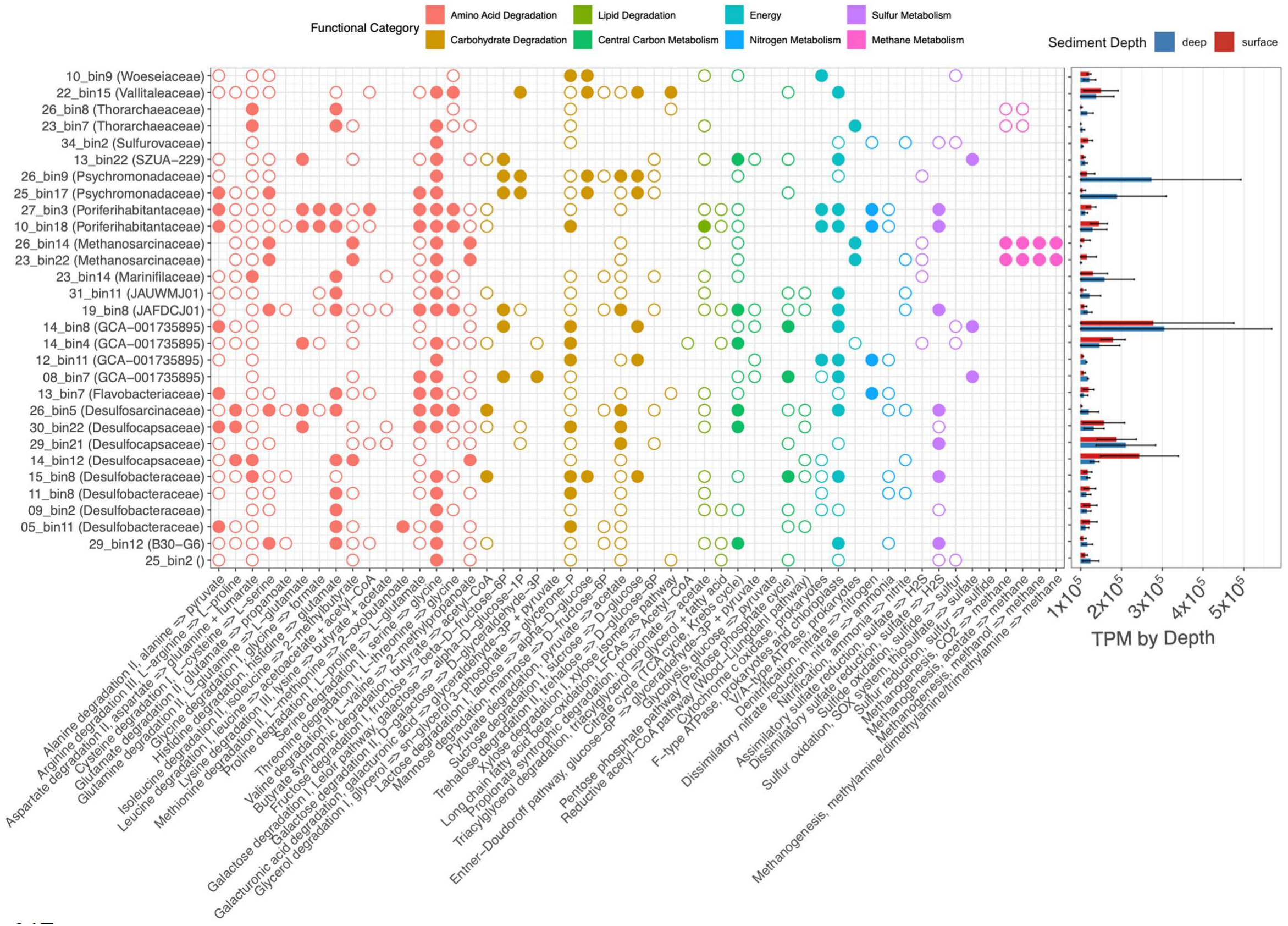
The distribution of metabolic pathways and the functional capabilities of the top 26 active MAGs by total TPM expression mapped plus two Asgard Archaea and two Methanogen MAGs. Pathways were considered present if 75% of the genes involved were found within the MAG, denoted by a solid circle, and partially present if more than 50% were found, denoted by an empty circle. The color of the circle indicates the general functional category of the pathways. The bar graph on the right indicates the total TPM of each MAG in surface and deep sediment separately, with error bars denoting +/- one standard deviation.

### The Functional potential of top active MAGs

Functional annotation of expressed genes revealed diverse substrate utilization, physiological, and biogeochemical functional capabilities of top MAGs. Most nitrogen cycling pathways were found but fragmented (Figure 3), with denitrification only present in 32 and nitrification being partially present in 66 MAGs. Sulfur cycling pathways were more complete and widespread among the top MAGs, and they were more frequently found as they were present in 58 MAGs. Complete methanogenesis pathways were found in the 4 MAGs in our dataset, all of which were identified as *Methanococcoides alaskense* within the *Methanosacrinaceae*.

### Methanogen activity in response to methane incubation

The difference in microbial activity between depth can potentially lead to differences in biogeochemical cycling and also responses to the addition of methane (Figures 4-7). *M. alaskense*’s activity was higher in the surface sediment (122.3 - 428.9 TPM) compared to the deep sediment (5.0 - 11.8 TPM); however, no significance was found (ALDEx2; adjusted p>0.05). Downregulation of various mcr subunits (−1.3 - −0.5 Log2FC) was also observed when methane was introduced, although this shift was not statistically significant (ALDEx2; adjusted p>0.05). In addition, the *M*. *alaskense* genome included complete pathways for all hydrogenotrophic, methylotrophic, and acetoclastic methanogenesis pathways (Figure 4). Other non-methanogenic genera were found to express various methanogenic genes. However, these genes were involved in other metabolic pathways so not indicative of methanogenesis

**Figure 4.**
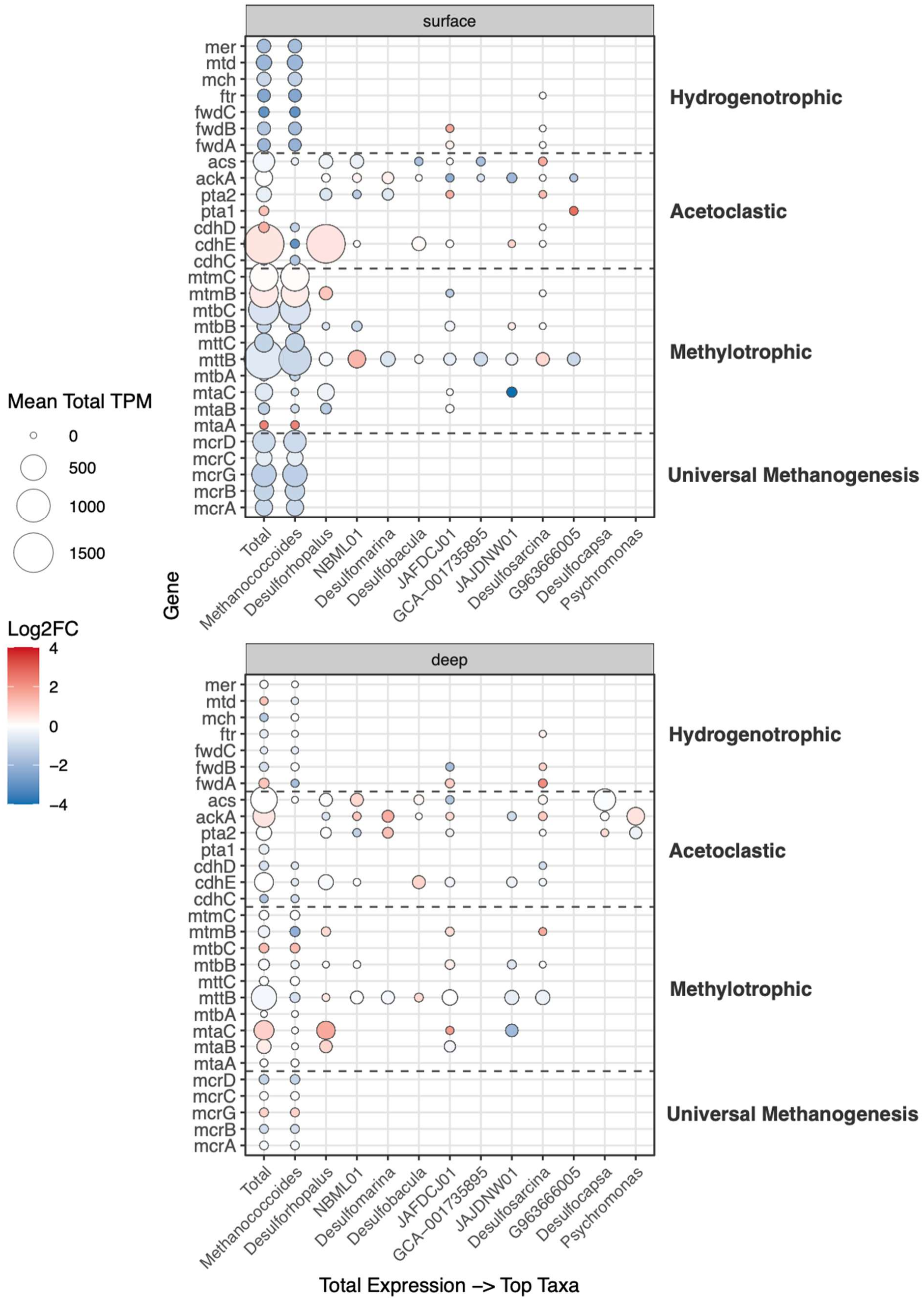
The expression of Methane cycling genes and their changes upon methane exposure for the total community captured by MAGs, followed by the gene expression and changes of major genera that contributed to the total expression level, separated by surface samples and deep samples. The size of the bubble indicates the level of expression as TPM summed in both minus methane and plus methane conditions. The color of the bubble reflects the Log2FC of the gene between minus methane and plus methane conditions, with red indicating upregulation during methane exposure. The genes were grouped into functional categories labeled on the right based on KEGG Modules, with genes labeled “Universal Methanogenesis” used in all three pathways.

### Impact of methane presence on nitrogen cycling

A diversity of nitrogen cycling genes were active in MAGs, although there were no transcriptional differences between methane treatments. Anammox was absent from the MAGs. Assimilatory nitrate reduction (nasD), and nitrogen fixation genes (nifD, nifK, nifH) were present but not actively transcribed. Nitrite reductases (nrfH, nrfA), a part of the dissimilatory nitrate reduction pathway (DNRA), was weakly present (31.8 & 11.9 TPM in deep, 6.5 & 33.3 TPM in surface) and expressed by members in the *JAUWMJ01*, *Desulfosarcina*, and *Trichloromonas* genera (Figure 5). For nitrification, despite the presence of *Nitrosopumilus*, the key ammonia monooxygenase (amo) gene was not detected in the MAGs. However, hydroxylamine dehydrogenase (hao) was present and active. In surface sediment, total hao TPM was 963.6, with *Desulforhopalus* contributing to the majority of the activity (723.1 TPM). Hao expression in the deep sediment was lower (479.2 TPM) and was predominantly expressed by *JAUWMJ01* (105.1 TPM) and *Desulforhopalus* (167.5 TPM). Under methane, weak changes of hao expression were observed (0.7 Surface Log2FC; −0.3 Deep Log2FC) but with no statistical significance found.

**Figure 5.**
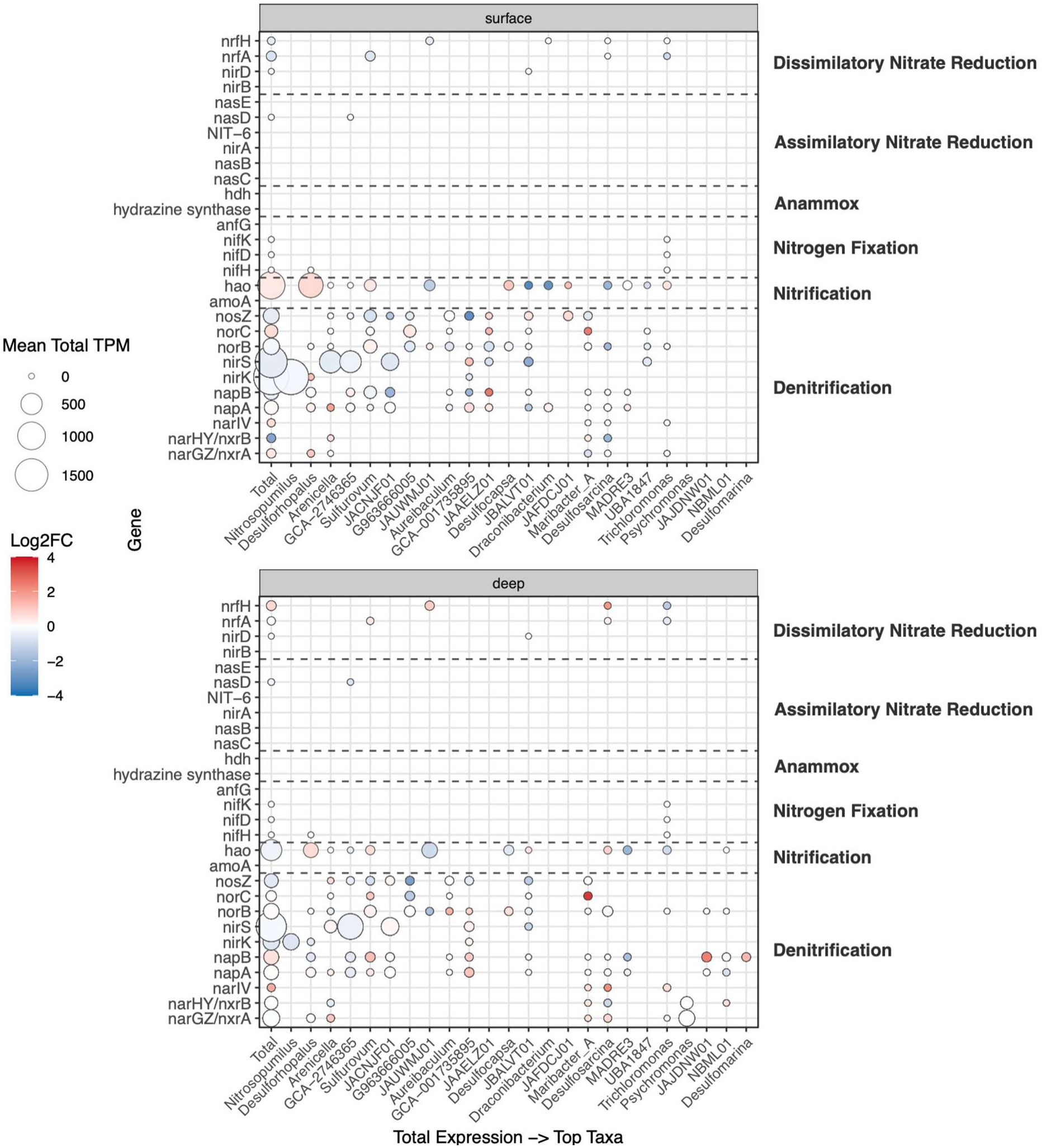
The expression of nitrogen cycling genes and their changes upon methane exposure for the total community captured by MAGs, followed by the gene expression and changes of major genera that contributed to the total expression level, separated by surface samples and deep samples. The size of the bubble indicates the level of expression as TPM summed in both minus methane and plus methane conditions. The color of the bubble reflects the Log2FC of the gene between minus methane and plus methane conditions, with red indicating upregulation in methane. The genes were grouped into functional categories labeled on the right based on KEGG Modules. Note that narHY/nxrB and narGZ/nxrA were used in nitrification as well as denitrification.

Denitrification was common throughout the Antarctic seep microbiome, and responded differently as a result of methane addition and between the sediment horizons (Figure 5). The subunits of two forms of nitrate reductase (nar, nap) were both active in surface sediments (9.1 - 165.8 TPM), while showing uneven impact by methane (−2.4 - 0.7 Log2FC). Two forms of nitrite reductase (nirK, nirS) were also present, and highly active (1790.6 and 1393.1 TPM, respectively). *Nitrosopumilus* accounted for the majority of the high nirK expression (1779.2 TPM), while genera *Arenicella* (555.9 TPM) and *GCA-2746365* (510.4 TPM) contributed mostly to nirS expression. The rest of the denitrification pathways (norB, norC, nosZ) were also active (99.3 - 224.9 TPM), mostly by taxa within the genera *Sulfurovum* and *G96366605*. In deep sediment specifically, nitrate reduction via nar was significantly more expressed compared to the surface (K00370; ALDEx2; adjusted p = 0.02), mostly attributed to *Psychromonas* activity (89.1 - 207.1 TPM). Denitrification from nitrite to nitrogen gas was also active (42.0 - 1225.5 TPM). Many genera in the community were involved in complete denitrification, including *GCA-2746365, Sulfurovum*, and *G96366605*. These nitrogen cycling genes displayed weak and uneven changes under methane, with no statistical significance found.

### Impact of methane presence on sulfur cycling

The surface microbial community was most closely linked to sulfur reduction. Sulfur reduction mediated by sreABC and CoADR genes (0 TPM), and assimilatory sulfate reduction (0 - 33.0 TPM), were largely absent and likely playing a minor role in benthic sulfur cycling. Genes facilitating complete sulfate reduction to sulfide (dsr, apr, sat), associated with traditional sulfur-reducing taxa, were abundant in the community and the subunits were predominantly expressed by genera *Desulforhopalus* (2.1 - 818.8 TPM), *Desulfomarina* (10.2 - 1592.6 TPM), *Desulfobacula* (4.9 - 680.9 TPM), and *Desulfocapsa* (0.0 - 725.6 TPM), with genera *MADRE3* and *Desulfosacrina* also contributing to the total. Sulfate reduction was relatively more abundant in the surface, as evidenced by increasing transcription of dsrB ( p = 0.005), sat (p = 0.007), dsrA ( p = 0.009), dsrM ( p = 0.02), and dsrP ( p = 0.04) compared to the deep. Surprisingly, while it appeared that there was a clear impact of methane addition on sulfate reduction, this was not supported statistically, highlighting the limited power to resolve potential impacts statistically. Regardless, the aforementioned sulfate-reducing taxons showed general increase in the surface while decreasing in deep sediments (Figure 6).

**Figure 6.**
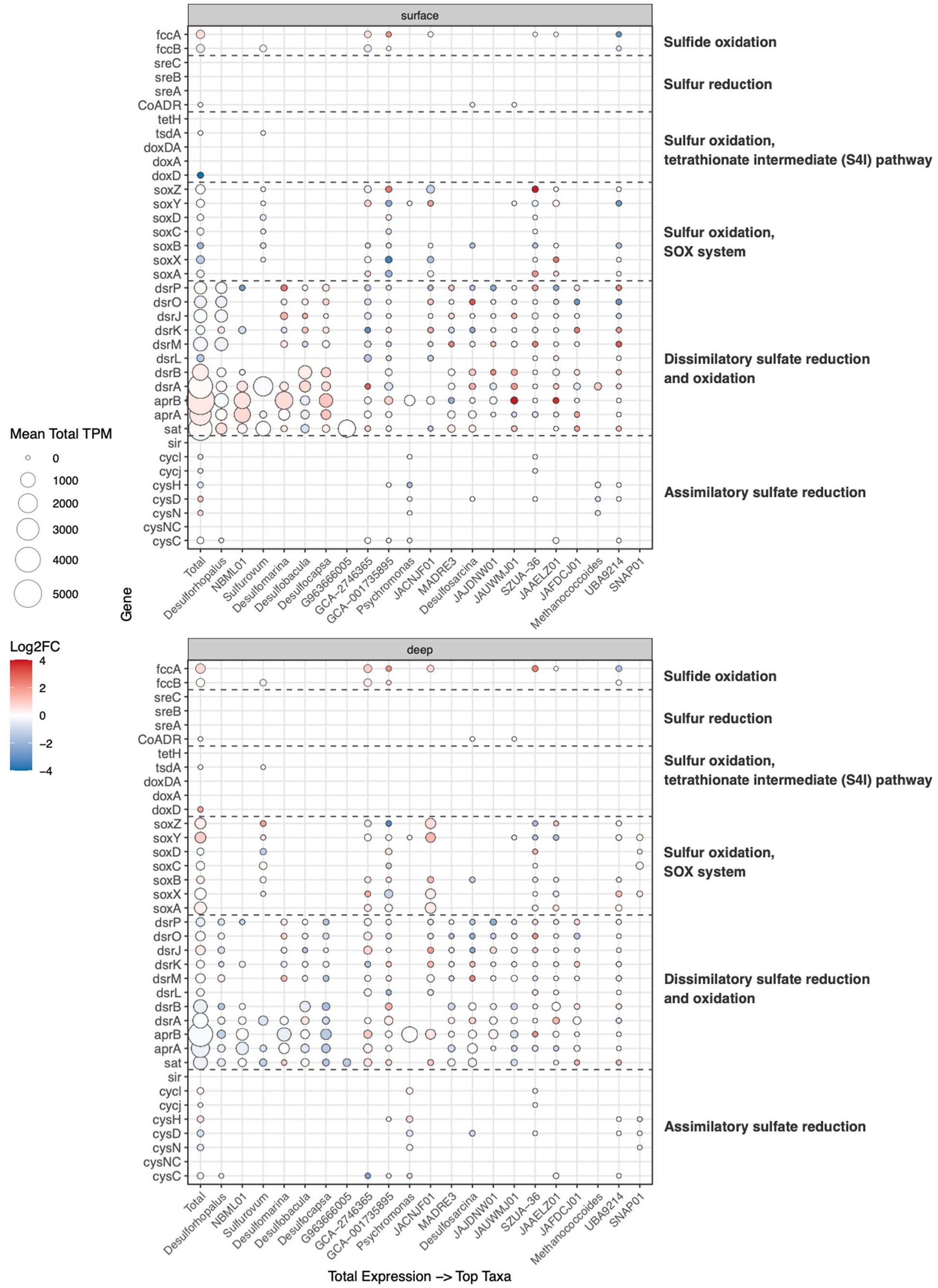
The expression of sulfur cycling genes and their changes upon methane exposure for the total community captured by MAGs, followed by the gene expression and changes of major genera that contributed to the total expression level, separated by surface samples and deep samples. The size of the bubble indicates the level of expression as TPM summed in both minus methane and plus methane conditions. The color of the bubble reflects the Log2FC of the gene between minus methane and plus methane conditions, with red indicating upregulation with methane. The genes were grouped into functional categories labeled on the right based on KEGG Modules.

**Figure 7.**
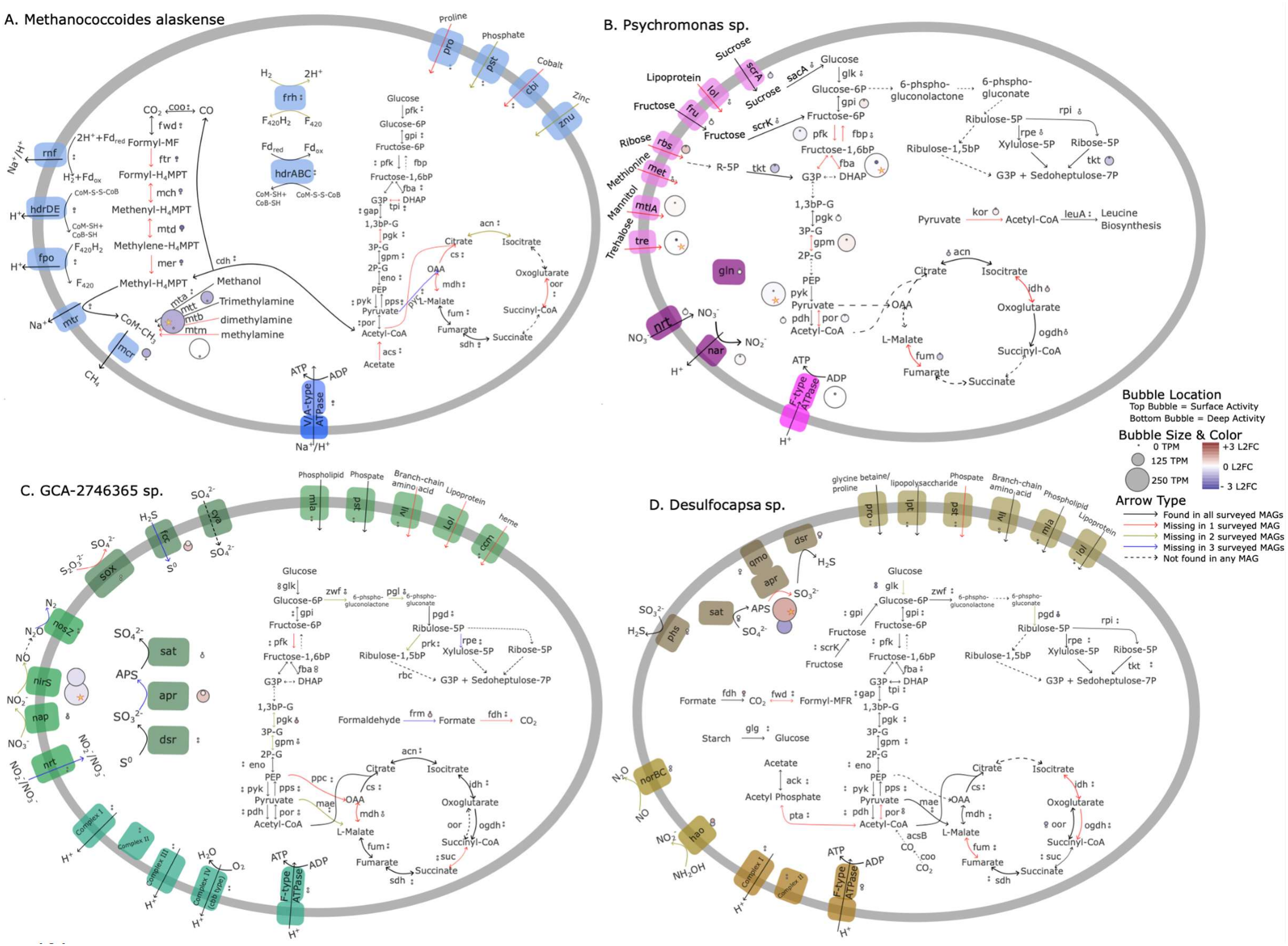
Metabolic reconstruction diagrams displaying the physiology of 4 active species, *Methanococcoides alaskense* (A), *Psychromonas sp*. (B), *GCA-2746365 sp*. (C), and *Desulfocapsa sp*. (D) MAGs involved in biogeochemical cycling in Antarctic cold-seeps. Important genes encoded by each MAG were denoted with gene abbreviations and the relevant substrates and products of the reactions. Full names of gene abbreviations can be found in Table A2. Arrows indicate the number of MAGs analyzed that were missing the gene. Bubbles next to each gene indicate the activity and change of expression in methane incubation of the specific gene in each species, represented by bubble size and color, respectively, with the top bubble representing surface sediment samples and the bottom bubble representing the deep sediment samples. The stars on specific bubbles denotes that the TPM surpasses 250, with the specific number mentioned in the results section.

The reverse, oxidative metabolism was also found, but less expressed in comparison at both depths, carried out mainly by the genus *GCA-2746365* (14.8 - 103.7 TPM) and *GCA-001735895* (0.0 - 100.5 TPM), with an overall uneven response to methane (−3.1 - 3.0 Log2FC). Other oxidative processes such as the S41 pathway (0 - 21.7 TPM) were weakly present in our dataset. Sulfur oxidation via the SOX system was more active in both surface (26.6 - 95.2 TPM) and deep (51.6 - 512.7 TPM) sediment across SOX gene subunits, involved in converting thiosulfate to sulfate, carried out by genera *Sulfurovum* (0 - 137.1 TPM) and *GCA-2746365* (1.9 - 47.4 TPM). Despite similar species active at both depth, deep sediment microbiomes increased SOX gene expression weakly (0.0 - 0.9 Log2FC) under methane exposure, but surface sediment microbiomes showed uneven decreases in SOX subunit expression (−2.0 - 0.2 Log2FC). These sulfur-oxidizing taxa also expressed sulfide oxidation genes (fccA, fccB; 119.3 - 238.2 TPM) in the sediment while showing an uneven negative response to methane (−0.5 - 0.7 Log2FC) in both surface and deep samples (Figure 6).

*Metabolic reconstruction of dominant MAGs in major biogeochemical cycling pathways Methanococcoides alaskense* was represented by 4 separate MAGs with 26_bin14 (85.05% completeness), 23_bin22 (88.45%), 17_bin4 (54.62%), and 25_bin1 (73.11%), and it appeared to be mostly using methylotrophic pathways to produce methane. While visual inspection indicated that energy generation (V/A-type ATPase, 10.2 TPM, −1.9 Log2FC), carbon cycling (gpi, −1.2 Log2FC; gap, −2.0 Log2FC ), and methanogenesis (mch, −1.5 Log2FC; ftr, −2.1 Log2FC) genes were downregulated in response to methane in the surface sediment, it was not statistically significant. Methylotrophic methanogenesis appeared to be the predominant mechanism of methanogenesis by M. *alaskense*, as the genes for utilization of methylamine (mtm, 210 TPM), dimethylamine (mtb, 278 TPM), and trimethylamine (mtt, 246.4 TPM) were highly expressed, while methanol (mta, 1.1 TPM) was weakly utilized by the organism in comparison (Figure 7A). Genes associated with hydrogenotrophic (frh, 1.5 TPM; hdrABC, 1.0 TPM) and acetoclastic (acs, 0.1 TPM) methanogenesis were present but were very weakly expressed. These core methylotrophic methanogenesis components, along with methyl-coenzyme M reductase (mcr, 80.7 TPM), appeared to be downregulated in response to methane addition (−1.2 - 0.0 Log2FC), but this downregulation was not significantly different between conditions (ALDEx2; adjusted p>0.05).

Two *Psychromonas* MAGs, 25_bin17 (63.32% completeness) and 26_bin9 (66.39%), were the most active heterotrophic denitrifiers, likely impacting nitrogen cycling in deep sediment. *Psychromonas sp.* appeared to be a modular denitrifier as its genome only encodes nitrate reductase gene (nar), which was actively expressed in deep sediment and minimally affected by methane (104 TPM, 0.1 Log2FC). Transporter genes for various simple sugar compounds such as ribose (rbs, 77.7 TPM) and sucrose (scrA, 40.8 TPM) were found to be active, and the substrates were subsequently catabolized in an active glycolytic (pyk, 276 TPM; fba, 571 TPM) pathway. The TCA cycle (ogdh, 20.7 TPM; fum, 51.7 TPM) and the pentose phosphate pathway (rpi,18.1 TPM; rpe, 16.7 TPM) were both relatively incomplete but still active; F-type ATPase was more active in comparison (230 TPM). In response to methane, various genes related to energy generation and nitrogen metabolism (pyk, −0.1 Log2FC; nrt, −0.1 Log2FC; ATPase, 0.0 Log2FC) remained unchanged in the deep sediment where *Psychromonas sp.* appeared most active (Figure 7B).

*GCA-2746365 sp.* with MAGs 13_bin22 (78.92% completeness), 21_bin18 (71.85%), 22_bin16 (71.5%), and 20_bin20 (64.96%) are the most active sulfur-oxidizing bacterium (SOB) that falls within the order SZUA-229. They are involved in both sulfur and nitrogen cycling, likely via chemolithoautotrophic, nitrite-reduction mediated sulfur oxidation. The MAG hosted weakly expressed genes for glycolysis, C1 metabolism, and components of the pentose phosphate pathway. ATPase expression was also low and largely unchanged by methane incubation (4.9 TPM, −0.2 Log2FC in surface; 8.2 TPM, −0.2 Log2FC in deep). The MAGs contained complete oxidative phosphorylation enzymes, including cbb3-type Cytochrome C oxidase, although it was minimally expressed. Multiple proteins capable of oxidizing sulfur species from different pathways were weakly to moderately active, such as the SOX system (7.1 surface TPM, 8.0 deep TPM), sulfide dehydrogenase (fcc, 42.7 surface TPM, 80.8 deep TPM), and the dissimilatory sulfite oxidoreductase system (dsr, 5.3 surface TPM, 5.0 deep TPM), which contained the dsrL subunit indicative of the enzyme’s oxidative activity. The activity of various sulfur-oxidizing proteins varied unevenly in methane incubation (−0.5 - 0.8 Log2FC). The organism also has the functional potential for nitrate (nap), nitrite (nirS), and nitric oxide (nosZ) reduction, with nitrite reductase notably highly expressed in our dataset (184 surface TPM, 309 deep TPM). In the presence of methane, nirS expression may have been slightly reduced (−0.5 surface Log2FC, −0.4 deep Log2FC) and may exert a large influence due to its high expression, but the overall metabolic shift, when considering all genes in the MAGs, was uneven in responses to methane (Figure 7C).

For *Desulfocapsa* MAGs 16_bin18 (88.08% completeness), 17_bin17 (84.03%), and 18_bin18 (82.09%), we found genes involved in dissimilatory sulfate reduction both present and expressed. These genes included sulfate adenylyltransferase (sat, 22.4 surface TPM, 11.8 deep TPM), adenylylsulfate reductase (apr, 320 surface TPM, 151 deep TPM ), and dissimilatory sulfite reductase (dsr, 32.5 surface TPM, 12.4 deep TPM). Under methane, these enzymes demonstrated moderate upregulation in the surface sediment (0.2 - 1.1 Log2FC) but what appeared to be downregulation in the deep sediment (−1.0 −1.4 Log2FC), although no significance was found at either depth. Additionally, the potential for nitrogen cycling was also found, as hydroxylamine dehydrogenase and nitric oxide reductase were expressed in both depths. The organism encoded complex I and II for potential oxidative phosphorylation, and it expressed ATPase (20.8 surface TPM, 11.5 deep TPM), with different responses to methane by depth (0.5 surface Log2FC, −0.4 deep Log2FC), for energy generation. Components of central metabolism were found but minimally expressed (Figure 7D), and other carbon metabolism genes such as formate dehydrogenase (fdh, 19.1 surface TPM, 6.4 deep TPM) and glycogen phosphorylase (glg, 0.7 surface TPM, 1.2 deep TPM) were also weakly expressed, with both visually slightly upregulated in the surface sediment (0.2 −1.3 Log2FC) and downregulated in deep sediment (−0.1 - −0.2 Log2FC).

## Discussion

In this study, we conducted genome-resolved metagenomics and metatranscriptomics, revealing a subset of microbial taxa present within an Antarctic methane seep and their activity across depth and methane exposure. Through metagenomic binning, we generated 300+ medium- to high-quality MAGs, which provided key insight into the taxonomic and functional diversity of the dominating bacterial and archaeal community (Figure 2). Pseudomonadota was most frequently found in our dataset and is known to dominate sediment communities worldwide, including Antarctic sediments (58, 59, 60). Other abundant groups, Actinomycetes and Bacteroides, have been found to associate with Antarctic soil but are also commonly found in coastal ocean sediment around the world (61, 62, 63). Desulfobacterota was highly abundant, consistent with anaerobic sulfate rich environments, a common occurrence in marine sediment, including CCS (64, 65, 13). However, despite phylum-level similarities, almost 90% of MAGs lack species-level classification, suggesting high levels of endemism as previously proposed for Antarctic microorganisms (66, 67, 32), with potential gene biodiversity that may not be represented elsewhere.

The most active members of the seep community consist of taxonomically and functionally diverse taxa (Figure 3). Several groups are capable of carbon remineralization through a variety of pathways. Psychromonadaceae MAGs oxidize carbohydrates using nitrate reduction, a pathway consistent with previous studies (68, 69). Poriferihabitantaceae, known to associate with sponges, use amino acids as their primary carbon source (70). Thorarchaeaceae MAGs were uniquely present in deep sediment and show limited carbon cycling capability, as complex carbohydrate degradation were uncaptured by our analysis, and sulfate-reducing taxa has the ability to use diverse substrates through the Krebs cycle and the Wood-Ljungdahl pathway to drive sulfur cycling (71). Active autotrophs are also found in CCS, such as Methanosarcinaceae that is involved in methanogenesis, with amino acid degradation capacity and Krebs cycle genes potentially used for carbon storage (72). Sulfur-oxidizing affiliated with the families Sulfurovaceae and GCA-001735895 were also found, capable for the oxidation of various sulfur compounds, while retaining the capacity for denitrification and carbon fixation through a reverse pentose phosphate pathway, consistent with recent literature (73). Overall, the functionally diverse microbial community discovered in Antarctic sediment is capable of driving carbon remineralization and key biogeochemical cycling such as various nitrogen and sulfur processes.

Furthermore, the microbial community and its activity was heterogeneous throughout the sediment. Significant differences between the gene expression in surface and deep sediment in many MAGs is expected in cold seep sediments, where strong redox gradients result in different nutrient content across depths (74, 75) and divergent physiological activities and responses (76, 77). Both *Desulforhopalus* MAGs, enriched in the surface, and the *UBA9214* MAG, enriched in deep sediment, have previously been associated with cold-seep environments (78, 79), and here we found their activity to be stratified, enriched only in part of the sediment. Overall, the differential activity of the microbial community supports different rates of biogeochemical cycling that vary at different depths.

Methanogen *Methanococcoides alaskense* was the only MAGs we found that was clearly involved in methane cycling, containing methyl-coenzyme M reductase (80, 81). The previously isolated species, notably from the arctic, has been shown to use trimethylamine (82), and our study supports the use of trimethylamine as the primary substrate. Trimethylamine, along with other methylamine species, is made available by benthic invertebrate activities (83, 84, 85, 86) and may lead to methane production. The CCS has dense infaunal communities (87) which is parsimonious with this explanation of a link between this pathway of methanogenesis where trimethylamine is the foundation of of production and its use by *M. alaskense* reduces competition for common methanogenic substrates with sulfate-reducing microbes (88, 89) likely resulting in high *M. alaskense* activity in the surface sediment.

Nitrogen cycling is well represented across the MAGs and includes connections to seep and non-seep specific processes. Denitrification is often significant in cold seeps (90, 26), and it was the dominant nitrogen-cycling process amongst the recovered MAGs here. We found nitrate reduction to be primarily associated with the genus *Psychromonas*, a heterotrophic facultative anaerobe found in cold marine environments (68, 91, 92), and show that *Psychromonas* are most active in deep sediment (Figure 7b). With no observable impact to *Psychromonas* activity under methane exposure (Figure 7b), it appears heterotrophic denitrification persisted at a similar rate within our experiments. However, given that denitrification-mediated methane oxidizers (dAMO) have been suggested as potential methane sinks at Cinder Cones Seep (36), potential changes in activity by *Psychromonas* or by dAMO-driven taxa could affect each other, as well as substrate limitation linked to methane oxidation at the site.

The subsequent steps of denitrification were performed mostly by sulfur-oxidizing bacteria (SOB) groups. The autotrophic denitrification process is important for nitrogen cycling in marine and cold seep sediments (29, 93, 94). We observed this as well, with active organisms in genera *GCA-2746365, GCA-001735895*, and *Sulfurovum*. These taxa are often not well characterized (95, 96) yet have been shown to express multiple active sulfur-oxidizing pathways, including the SOX system and the dsr pathway (97), in conjunction with nitrite reduction to couple sulfur and nitrogen cycling (Figure 7c). Oxygen can also be used as a terminal electron acceptor in addition to nitrogen, as MAGs encode cbb3-type Cytochrome C to allow aerobic respiration in microaerophilic environments (98), typical for sulfide-oxidizing autotrophic denitrifiers (99, 100). In addition, SOB activity is typically found in near-surface sediment (101), but our data suggest the process is occurring in both surface and deep sediment. Despite not having statistical significance, nirS is observably downregulated at both depths in the presence of methane while the other genes involved in *GCA-2746365* metabolism are unevenly changed, suggesting possible persistence but a slower rate of bioavailable nitrogen removal by the group. Overall, our results show a diversity of connections between seep process (sulfide oxidation and methane presence) and the processes that impact the abundance of bioavailable nitrogen.

A large part of Antarctic sediment sulfur cycling from our dataset is dissimilatory sulfate reduction, carried out actively by sulfate-reducing bacteria (SRB) in genera *Desulforhopalus*, *Desulfomarina*, and *Desulfocapsa* (Figure 6). Active sulfate reduction is typical for cold seeps around the world (102, 103), and expected in CCS especially as this site lacks a sulfate-methane transition zone (13). However, despite Thurber et al. (13) finding sulfate-reducing taxa to be consistently dispersed vertically in CCS sediment, we found sulfate reduction to be significantly more active on the surface. *Desulfocapsa* MAGs, the most active member, potentially carry out sulfur disproportionation and dissimilatory sulfate reduction (104), utilizing the expressed sat-apr-dsr modules to transform sulfur species in the benthic sediment. In conjunction with the lack of ANME-SRB found in CCS (36), AOM-independent sulfur cycling is likely to be prominent in the cold seep community (31). Although lacking statistical significance, the observed divergence in expression of sulfate reduction genes (upregulated in shallow and down regulated in deep sediment) show a stratified system across depth. This suggests that the introduction of methane would change the redox profile of sediments and therefore impact the optimal depth, and likely rate, of sulfur cycling in emerging Antarctic cold seeps via the activity of *Desulfocapsa* and related species, driving significant changes across multiple biogeochemical cycles.

One of the goals of this study was to identify the impact of adding methane to the taxa present, however here we found that the dominant processes that are characterized by MAGs were driven largely by depth and not the addition of methane (Figure 3). Many of the key processes at seeps are tangentially related to methane, and in shallow systems seepage drives stronger redox potentials, with anaerobic processes dominating that may not be directly tied to methane oxidation or formation. Here we found a diversity of sulfur and nitrogen processes that were abundant at areas of seepage, even if unaffected by methane addition. This highlights the multifaceted impact of seepage, rather than the direct impact of methane. As a result, methane oxidation did not appear to be a dominant process here, at least within the MAGs resolved. If methane oxidation is not energetically favorable in contrast to other metabolic processes by taxa that can outcompete them, that may lead to unrestricted methane release until the habitat stabilizes (105).

It is important to highlight that other processes are occurring that are not captured by MAG based approaches. Through short read analysis of the metagenomes in this study, Wynne et al., (36) established a number of putative links that implicate denitrification as a driver of methane oxidation in these samples, with the absence of ANME-SRB consortia and the presence of the denitrification-mediated Anaerobic Methane Oxidizer (dAMO) genera *Candidatus Methanoperedens* and *Methylomirabilis*. However, neither taxa were assembled into MAGs (Figure 2) and represent one of many processes overlooked using genome-resolved analysis. In addition, bacterial MAGs far outweighed the number of archaeal MAGs generated (294 bacterial: 10 archaeal). This is a common outcome of MAG assembly, likely due to low abundance of archaea and greater understanding of bacterial genome composition across environments (106). Given the strong influence of low-abundance organisms on ecosystem function including but not limited to archaea (107), we note that our findings disproportionately represent high abundance, bacterial groups. While this may seem superficial for the habitat, we found unexpected links between N and S processes as well as a diverse metabolic capability that is divergent from in culture representatives from the species (Figures 3-7). This highlights the power and need for MAG based approaches that will only increase in their impact as bioinformatic processes allow better reconstruction of MAGs.

## Conclusion

Methane seeps are known to shift the overall function of a variety of biogeochemical processes, both directly as well as through modifying the redox environment throughout the sediment. Through the lens of metagenome-assembled genomes from Antarctic cold seep sediment, we resolved significant shifts with depth with divergent microbial processes at these depths. Denitrification was common throughout the sediment, but nitrate reduction was more expressed in deep sediment compared to the surface by the genus *Psychromonas.* In contrast, nitrite reduction was more uniform across the depths when expressed by the genus *GCA-2746365*. Sulfur cycling was more active in the surface sediment, and driven by *Desulfocapsa* alongside methanogenesis by *Methanococcoides alaskense.* This all supports a system where anaerobic organic matter degradation is active with direct ramifications on major biogeochemical cycling, and highlights the particular mechanisms by which seepage alters foundational benthic ecosystem function beyond simply methane release and chemoautotrophic production.

While it was intriguing that methane addition had minor and non-significant impacts on the processes at these sites, none of the MAGs that were recovered from these experiments are known methanotrophs. Small shifts in the various gene expressions, across multiple treatments and replicates, have begun to indicate the ramifications across various processes that may be better resolved as genome assembly approaches advance, as well as statistical and experimental design approaches that can tease apart shifts in the highly biodiverse natural sediment communities. As Antarctic marine systems are expected to experience enhanced methane mobilization with time (109) and in particular under future climate scenarios, continued research on the impact of methane input is critical based on the tantalizing results here that may ultimately affect nutrient exchange between sediments and overlying waters, broadly impacting sediment biogeochemistry and benthic ecosystem functions (110, 111).

Data availability

Sequences and raw data can be found in the NCBI Sequence Read Archive at BioProject PRJNA1482814. All MAGs are available from FigShare (doi.org/10.6084/m9.figshare.33944425). Code and processed data are available on Zenodo (doi.org/10.5281/zenodo.22681168).

## Acknowledgement

We would like to thank University of California Santa Barbara’s Center for Scientific Computing (CSC) and Oregon State University’s Center for Quantitative Life Sciences (CQLS) for providing computational resources and sequencing support required to complete this project. We would like to thank all those working within the US Antarctic program to support science, especially USAP divers Rob Robbins, Steve Rupp, Alex Brett, and Shea Gilkinson without whom this research would not be possible.

## Appendixes

(Separate csv file attached in “Other Flies” section)

Table A1: Table of statistics for all MAGs captured through our bioinformatic pipeline in this study, including CheckM2 and GTDB-tk results.

(Separate csv file attached in “Other Flies” section)

Table A2: Abbreviations, KEGG Orthology ID definitions, and the full names of all the genes used in the metabolic reconstruction figure.

